# Linker histone H1.X Interacts with Non-Homologous End Joining and Promotes DNA Double Strand Break Repair

**DOI:** 10.64898/2026.12.13.773664

**Authors:** Darren Arbon, Mona Elmokadem, Grant Stewart, Christopher Bruce, Karl Nightingale, Mark Jeeves, Michael Overduin, Yuliya Kremenska, Theo Kantidakis, Lorena Diaz Sanchez, Boris Kysela

## Abstract

Linker histones are family of related proteins thought to act as architectural components of chromatin. The biological roles of individual linker histones are poorly understood. Here we show that the least characterized variant, H1.X, is required for the efficient DNA double-strand break (DSB) repair in human cells. Depletion of H1.X leads to accumulation of unrepaired DSB and decreased survival after DNA damage. The mechanistic analysis revealed that H1.X interacts with LigaseIV/Xrcc4 repair (LX) complex and stimulates its ligation activity. This interaction is regulated by phosphorylation of a unique serine residue in the globular DNA binding domain of H1.X. These findings point to the active role for H1.X in DSB repair and challenge the traditional view of linker histones as passive structural stabilizers of higher-order chromatin.

**One Sentence Summary:** Linker Histone H1.X Interacts with Non-Homologous End Joining and Promotes DNA Double Strand Break Repair

---

Ionizing radiation and many anti-cancer drugs cause DNA double-strand breaks (DSB), the critical lesion for cell survival. In human cells, the majority of DSB are repaired by non-homologous end joining (NHEJ) that is complemented by homologous recombination (HR). The nucleus represents a challenge for DNA metabolism and contribution of chromatin to outcomes of DSB repair is not fully understood. Linker histones are architectural components of higher-order chromatin structure, considered to act as general repressors of physiological processes in chromatin (*1*). Accordingly, our previous findings demonstrated that bulk linker histones strongly inhibited DSB ligation and their phosphorylation by DNA-dependent protein kinase (DNA-PK) was required to recover LX ligation activity (*2*). There are seven linker histones that are ubiquitously expressed in human somatic cells (*3*), all of which were searched for the presence of the canonical DNA-PK phosphorylation sites. The consensus DNA-PK sequence (S/T-Q) is only present in H1.X and H1.0 (Fig S1). The SQ site in H1.X is conserved from *Homo sapiens* through to *Gallas gallas*, (Fig S2), and is also highly conserved in H1.0 (Fig S3). Interestingly, we found that DNA-PK phosphorylates H1.X *in vitro*, with little phosphorylation observed for H1.0 (Fig 1A). To establish the individual role of H1.X in the NHEJ, we have reconstituted *in vitro* end-joining reaction as described previously (*2*). Surprisingly, the purified recombinant H1.X very efficiently and specifically stimulated the ligation activity of LX complex (Fig 1B, C). This unexpected observation pointed to a possibility of a complex functional interplay between individual linker histone variants in DSB repair. Since H1.X is a ubiquitous but much less abundant member of linker histone family (*4*) we have also tested the most common linker histones H1.2 and H1.3. Unlike H1.X, both most expressed variants exhibited a strong inhibitory effect on LX ligation activity (Fig 1D).

**Figure 1:**
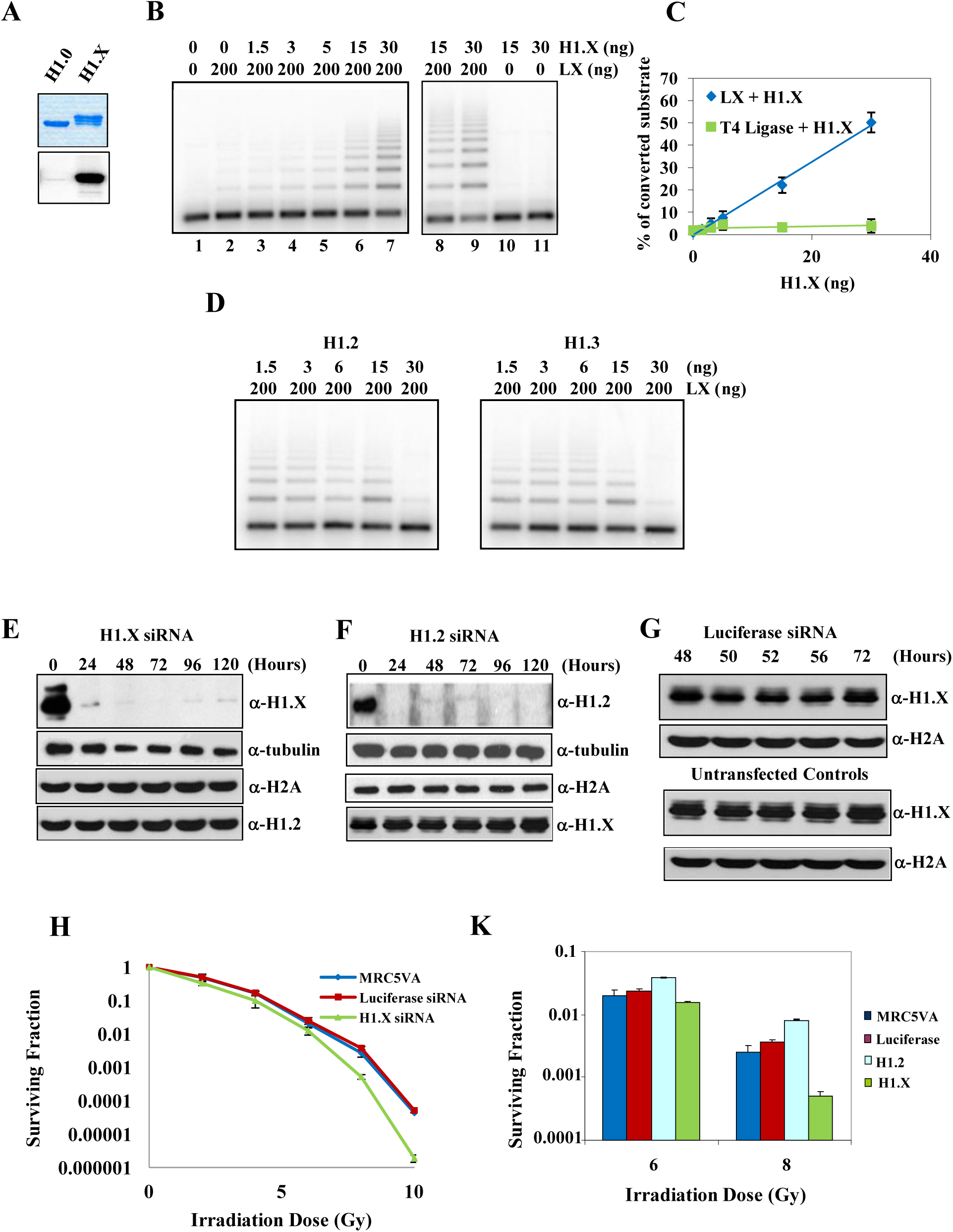
**(A)** DNA-PK mediated phosphorylation of H1.X and H1.0. **(B,C)** Rare histone H1.X specifically stimulates ligation activity of LX complex. **(D)** Under identical conditions, both H1.2 and H1.3 common linker histones inhibit LX ligation activity. **(E,F,G)** siRNA mediated knock-downs of H1.X under optimized conditions compared to controls. **(H)** siRNA depletion of H1.X decreases clonogenic survival of human fibrobasts. **(K)** Depletion of H1.2 increases cellular resistance to higher doses of radiation compared to controls (p≤0.01).

To investigate the role of H1.X *in vivo*, the expression of H1.X protein was inhibited in human MRC5VA fibroblasts by siRNA. A substantial and specific reduction in the expression level of H1.X was maintained for up to 5 days post-transfection (Fig 1E) with no off-target effects observed for the expression levels of the control core H2A and linker H1.2 histones. Similarly, no changes in expression levels of H1.X and H2A proteins were observed in the control cells transfected with Luciferase and H1.2 targeting constructs (Fig 1F, G). The sustained inhibition allowed analysis of H1.X and H1.2 depletion on DNA damage responses *in vivo*. The H1.X targeted cells showed significant reduction in the cell survival after exposure to ^60^Co γ-rays when compared to non-transfected and mock-transfected cells (Fig 1H). On the contrary, the cells targeted for linker histone H1.2 showed statistically significant increased survival at higher doses compared to the controls (Fig 1K). Similar enhanced resistance to DNA damaging agents was previously reported for mouse embryonic stem cells depleted for the three most common linker histone variants, including H1.2 (*5*).

In principle, the impact of an absence of any linker histone on nuclear processes could be mediated *via* its structural role regulating chromatin competency or by a direct role in the process itself. Previous studies show that establishing compacted chromatin by linker histones represses gene expression (*2*), DNA replication (*6*) and repair (*7*). Moreover, H1 variants also exert gene-specific effects by interactions with particular transcription regulators (*8,9,10*). To address a possible impact of H1.X depletion on global gene expression via altered nucleosome spacing we investigated the MNA-se chromatin digestion patterns (Fig 2A). No differences were found in H1.X depleted cell when compared to controls. Similarly, no significant change in four epigenetic expression activation and repression markers was observed in H1.X depleted cells (Fig 2B). To determine whether H1.X absence alters expression of key DNA damage signaling and cell cycle checkpoint regulation proteins, the levels of DNA-PKcs, NBS1, SMC1 and p53BP1 proteins were checked in the absence of DNA damage and then at indicated intervals up to 24h following exposure to ionizing radiation. No differences in the expression levels of the analyzed proteins were found in H1.X depleted cells (Fig 2C). Similarly, no defects in the activation of DNA-PKcs, NBS1, SMC1 and p53BP1 were found in H1.X depleted cells using phosphor-specific antibodies against critical phosphorylated residues (Fig 2C). In eukaryotes, the cell cycle responses to DNA damage are coordinated by phosphorylation-based transduction cascades mediated by activation of two critical checkpoint kinases Chk1 and Chk2 (*11,12*). Consequently, their potential effects were investigated. Consistent with the damage signaling data, the levels of Chk1^S345P^ and Chk2^T68P^ in response to ionizing radiation were found to be unchanged in H1.X depleted cells, suggesting normal activation (Fig 2D). The effects of irradiation on cell cycle progression and the checkpoint function were analyzed using flow cytometry. No differences were found in any cell cycle parameter investigated between H1.X depleted undamaged cells and controls (Fig 2E). Significantly, the H1.X depleted cells exhibited an increased G_2_M cell cycle delay after exposure to 5Gy of ionizing radiation (Fig 2F and Fig S4-S9). In the absence of a cell cycle checkpoint defect the increased G_2_M delay is symptomatic of increased amount of unrepaired persistent DNA damage. In H1.X depleted cells a high proportion of radiation induced γ-H2AX DNA damage foci remained unresolved after 24h of repair (Fig 2G, H). The unresolved repair foci are invariably associated with unrepaired DSB and radiation sensitivity phenotype. This clearly indicates that inhibition of H1.X protein expression significantly compromised DSB repair. We also investigated the recruitment of MDC1, p53BP1, BRCA1 or RAD51 to the repair foci in the H1.X depleted cells. In all cases, the elevated levels of these foci correlated closely with elevated levels of γ-H2AX foci (Fig 2L, K).

**Figure 2:**
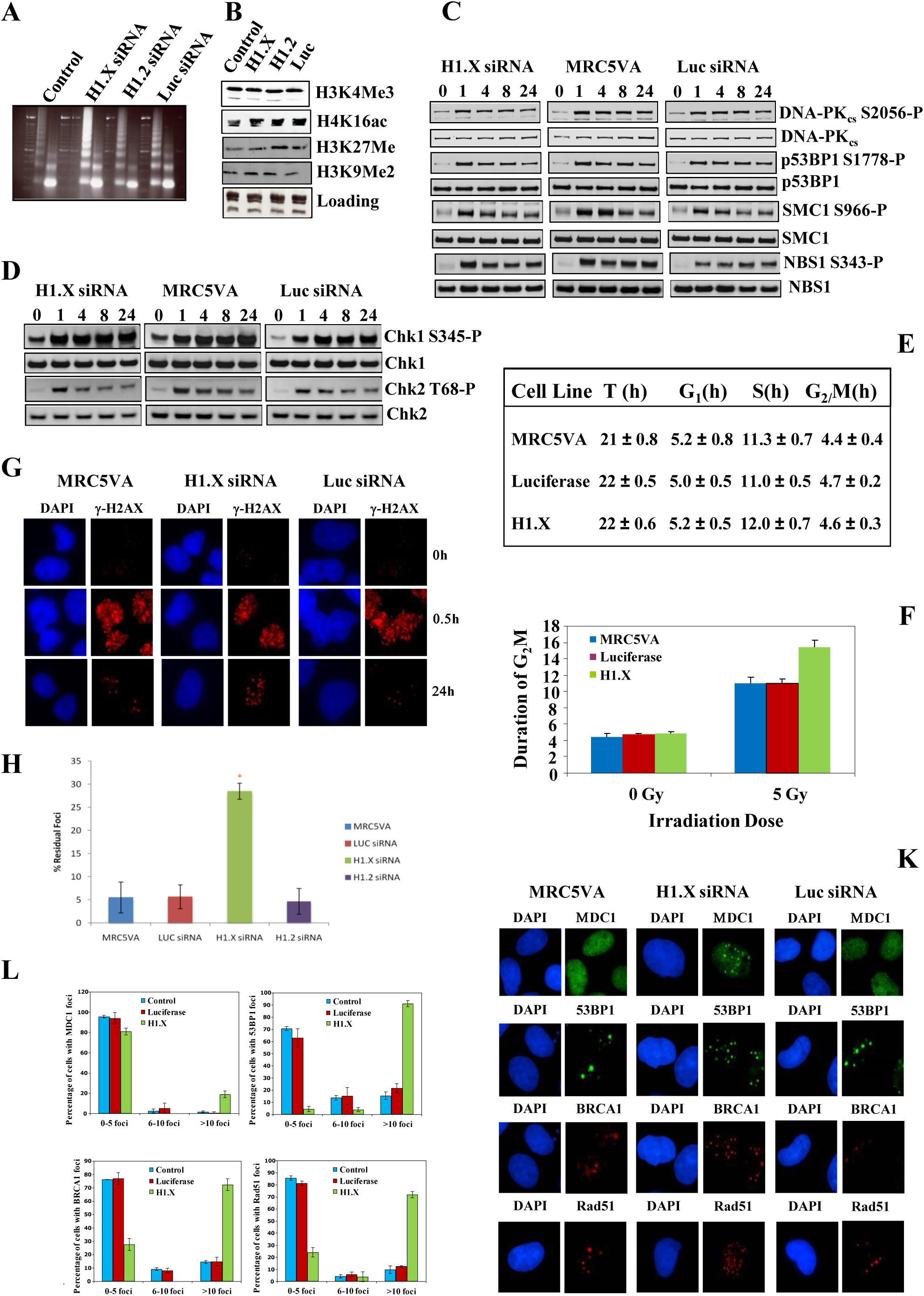
**(A)** Nucleosomal repeat length remains unchanged in H1.X depleted cells. **(B)** No changes in the levels of core histones transcriptional activation and inhibition markers have been found in H1.X depleted cells. **(C,D)** Absence of H1.X protein has no effect on expression and activation of key DNA damage signaling and cell cycle checkpoint regulators. **(E, F)** Absence of H1.X has no impact on the cell cycle in undamaged cells but significantly increases G2M delay upon irradiation. **(G,H,L,K)** A large proportion of DNA damage foci remains unresolved after 24h repair.

The presence of unrepaired DNA breaks was further verified by pulse field gel electrophoresis (Fig 3A, B). The initial amounts of DSB after exposure to ionizing radiation between H1.X depleted cells and controls were similar (Fig 3C). The controls also effectively repaired DSB over 24h repair interval. In contrast, the repair analysis revealed a substantial proportion of unrepaired DSB in H1.X depleted cells (Fig 3D). Intriguingly, the repair kinetics shows normal early repair, with the defect detected only at later stage after 24h. This type of defect is linked to specific DSB arising in heterochromatin (*13,14*).

**Figure 3:**
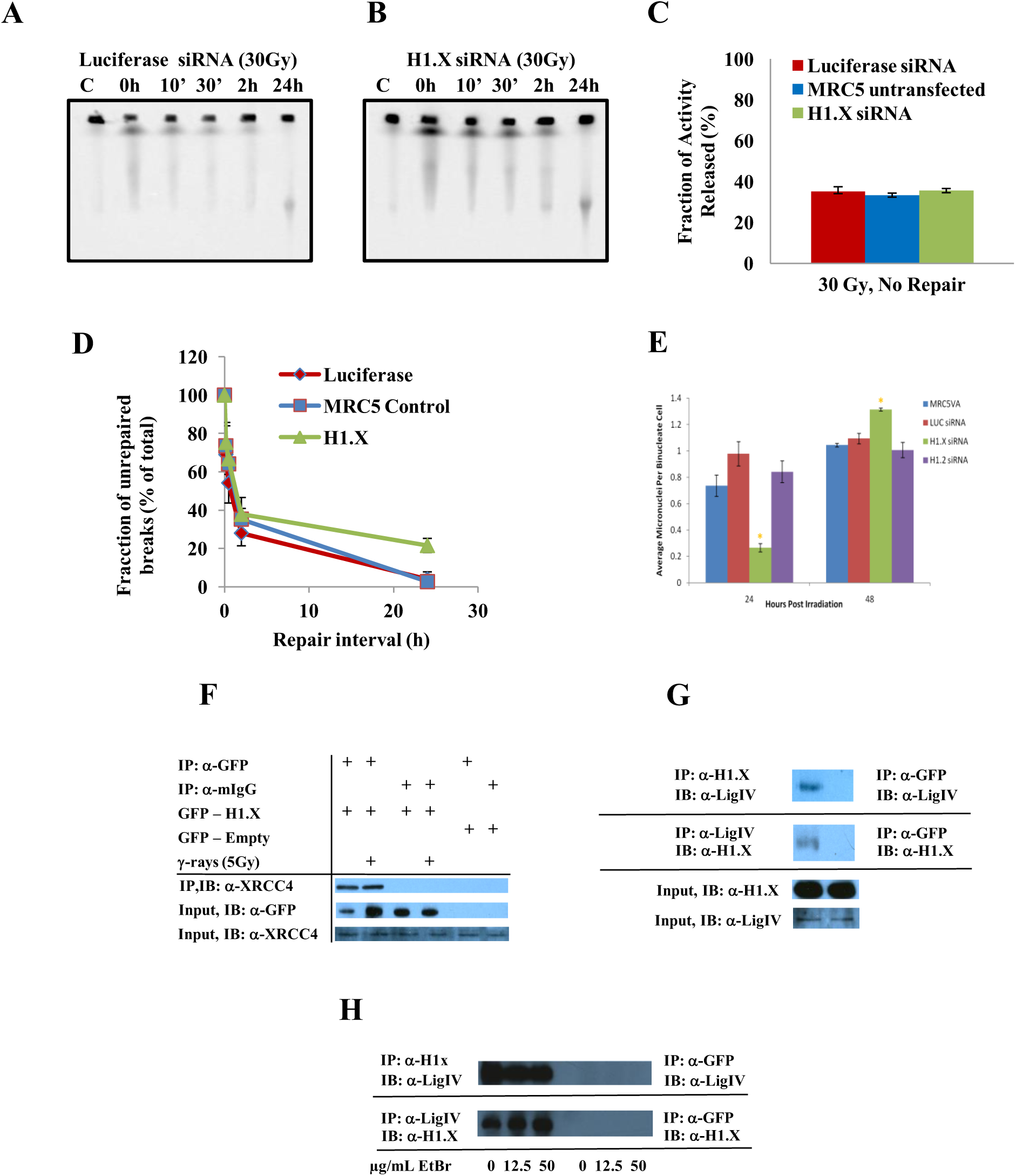
**(A,B,C,D)** PFGE analysis of DNA damage induction and repair kinetic in H1.X depleted cells compared to controls. **(E)** Elevated frequencies of acentric chromosomal fragments were found in the absence of H1.X protein. **(F,G,H)** H1.X specifically interacts with LigaseIV/XRCC4 complex.

The repair of heterochromatin DSB in G1/G0 is LX and DNA-PK dependent but appears to require additional unknown factors (*15*). Interestingly, in G1/G0 the H1.X localizes almost exclusively to nucleoli (*16*), (Fig S10), the key nuclear compartments that require selective heterochromatinization for regulation of biosynthesis of ribosomal subunits and overall stability (*17*). The ultimate outcome of failed DSB repair is the formation of an unrepaired acentric chromosomal fragment (micronucleus) in mitosis. An increased frequency of micronuclei was apparent in H1.X depleted cells (Fig 3E, Fig S11) which further supports the direct involvement of H1.X protein in the repair of DSB.

Since LX activity is stimulated by H1.X as observed *in vitro* (Fig 1B), we explored their interaction *in vivo*. When analyzed by size-exclusion chromatography, the H1.X protein (MW∼20kDa) co-eluted with the Ligase IV protein within a high molecular weight area between 158kDa and 670kDa (Fig S12). To test directly whether H1.X protein directly interacts with LX complex components, GFP-tagged H1.X fusion protein was stably over-expressed in MRC5VA cells (Figure S10). Significant interaction with endogenous Xrcc4 protein was evident by immunoprecipitation using GFP specific antibody (Fig 3F). The reciprocal interaction of H1.X with LX complex was further substantiated by co-immunoprecipitation of endogenous proteins with either α-LigIV or α-H1.X antibodies in the non-overexpressed background (Fig 3G) and in the presence of an intercalating agent to remove DNA-binding-mediated false positive interactions (Fig 3H). Taken together the data support *in vivo* formation of stable stimulatory complex between H1.X and LX complex.

Finally, we investigated the potential significance of the DNA-PK mediated phosphorylation of H1.X protein for its functional interaction with LX complex. The serine residue of the SQ motif (S49) is maintained in vertebrate H1.X orthologs, together with the surrounding 20 amino acids, which delineate the beginning of the highly conserved central globular domain (Fig S2) (*3*). The structure of this globular domain includes 3 α-helices and two separate DNA binding sites (*18*). The first site is formed by a classical winged-helix motif formed by N-terminal helix 3 and C-terminal helix 1 including S49 (Fig 4A), while the second site comprises a conserved cluster of basic residues on the opposite side of the domain (Fig 4B, C). This allows linker histones to bridge two different DNA molecules (*19*) and suggests a possible mechanism in DSB repair. Based on electrostatic surface modeling of H1.X the phosphorylation of S49 could disrupt DNA binding by creating negatively charged area that would come into a close proximity with negatively charged DNA backbone (Fig 4B, C). To verify if the conserved SQ motif in the globular DNA binding domain forms the main DNA-PK phosphorylation site (Fig 1A), the phosphorylated recombinant H1.X was purified by SDS-PAGE and phosphopeptide mapped by collision induced dissociation (CID). This analysis confirmed the phosphorylation of H1.X peptide KYSQLVVETIRRL that contains three potential phosphorylatable residues (Fig 4D). Whilst this technique can identify the presence of a modification, it does not necessarily specify which exact residue is modified. Sequence analysis showed the tyrosine residue is only conserved in H1.0, the threonine is not conserved, and the serine is conserved in all linker histones. The glutamine residue conforming to the canonical consensus motif is only present in H1.X and not conserved amongst other somatic linker histones. This suggested that the SQ motif could be a critical site for DNA-PK phosphorylation of the H1.X protein. To verify this possibility, site-directed mutagenesis (SDR) was used to replace this serine with alanine. As expected, DNA-PK mediated phosphorylation of the purified mutant protein (Fig 4D bottom) was substantially reduced. Since the SQ motif is a part of the predicted DNA binding domain, its phosphorylation could regulate the H1.X/LX interaction with DNA. To investigate this possibility the H1.X protein was phosphorylated with DNA-PK, repurified and employed in *in vitro* reactions. This revealed that the phosphorylated H1.X protein loses its ability to efficiently stimulate the reaction catalyzed by LX complex (Fig 4E). To analyze the mechanism, identical reactions were reconstituted in the absence of Mg^2+^ to prevent ligation, allowing the impact of H1.X-mediated DNA binding on the LX interaction to be assessed. No stable DNA-protein complexes were detected with either the isolated LX or H1.X proteins, but two distinctive DNA-protein complexes were identified with both proteins present at concentrations which are most active in ligation stimulation (Fig 4F). No complexes were formed in the presence of phosphorylated H1.X protein. This suggests that non-phosphorylated H1.X stabilizes the LX complex interaction with DNA ends enabling more efficient ligation (Fig 4F).

**Figure 4:**
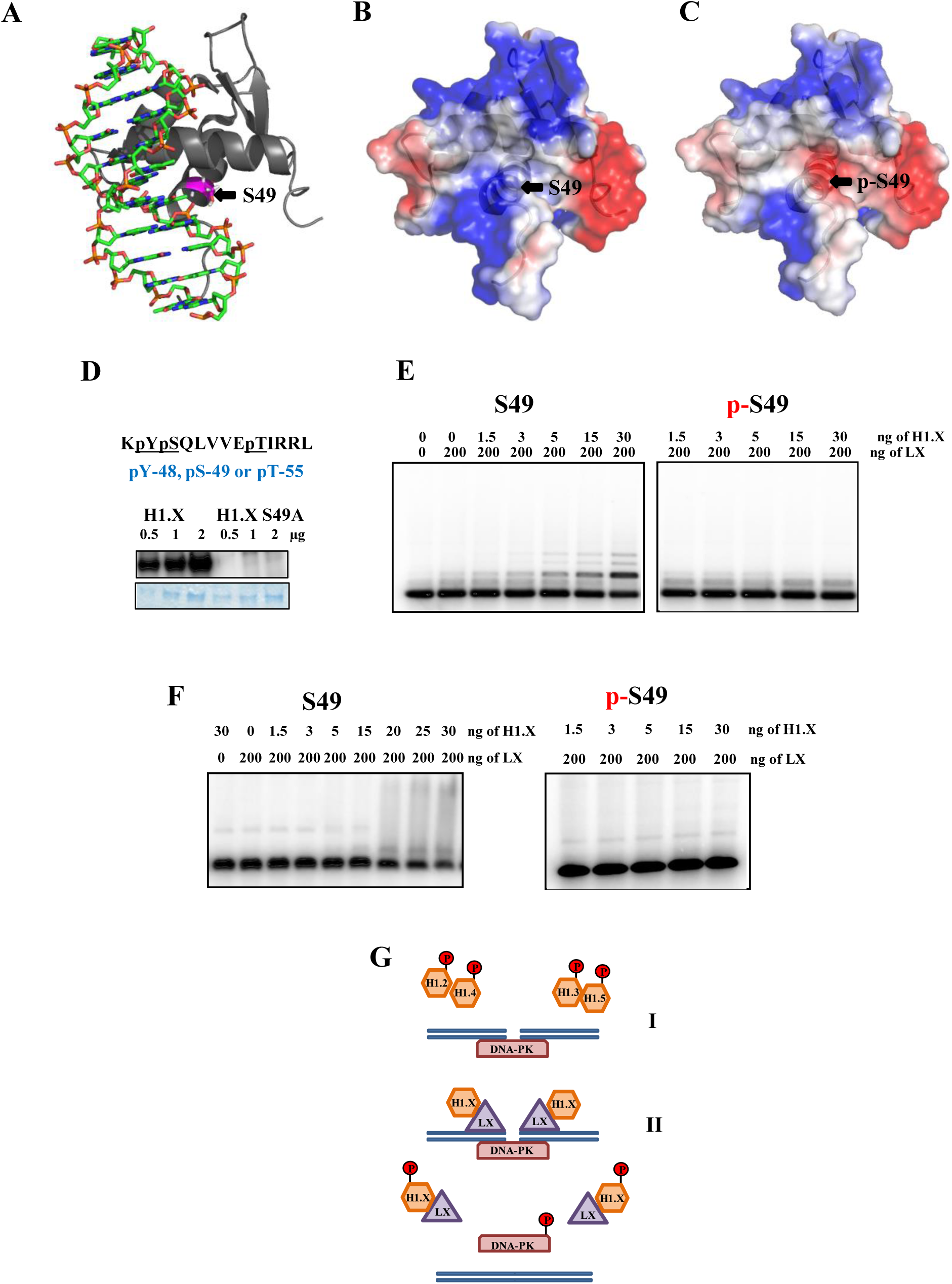
**(A,B,C)** Structural model of H1.X binding to DNA and impact of S49 phosphorylation on electrostatic surfaces of H1.X protein involved in DNA interactions **(D)** Substitution of serine for alanine in position 49 largely abolishes the phosphorylation by DNA-PK. **(E,F)** Phosphorylated H1.X protein loses its ability to stimulate the ligation activity of LX complex via the loss of stabilization of DNA/protein complex. **(G)** Two stage model for DNA-PK and H1.X function in DSB repair in heterochromatin.

Recently published data highlighted the importance of linker histones ubiqitylation to create the platform for binding of DNA repair factors to chromatin (*20*). Our results extend this role and support a model where specific linker histone variants play an active role in DSB rejoining directly via two-stage interaction of DNA-PK with linker histones in non-homologous end joining process (Fig 4G). First, upon induction of DNA damage, the DSB are bound by common linker histones variants in a non-specific manner, consistent with their abundance and high DNA binding on and off rates (*21*). Upon phosphorylation by DNA-PK (Fig S13) (*2, 10*), these are released from DNA ends leaving them accessible to end-joining. In specific nuclear locations (e.g. nucleoli), the H1.X complex then facilitates binding of LX to DNA ends, stimulating its ligation activity. When ligation is complete, DNA-PK phosphorylates H1.X and autophosphorylates itself (*22*) allowing dissociation from DNA and restoration of the original chromatin structure.

## Acknowledgments

This work was supported by United Kingdom Medical Research Council (MRC), Biotechnology and Biological Sciences Research Council (BBSRC) and The Royal Society grants.

---

**Figure S1.**
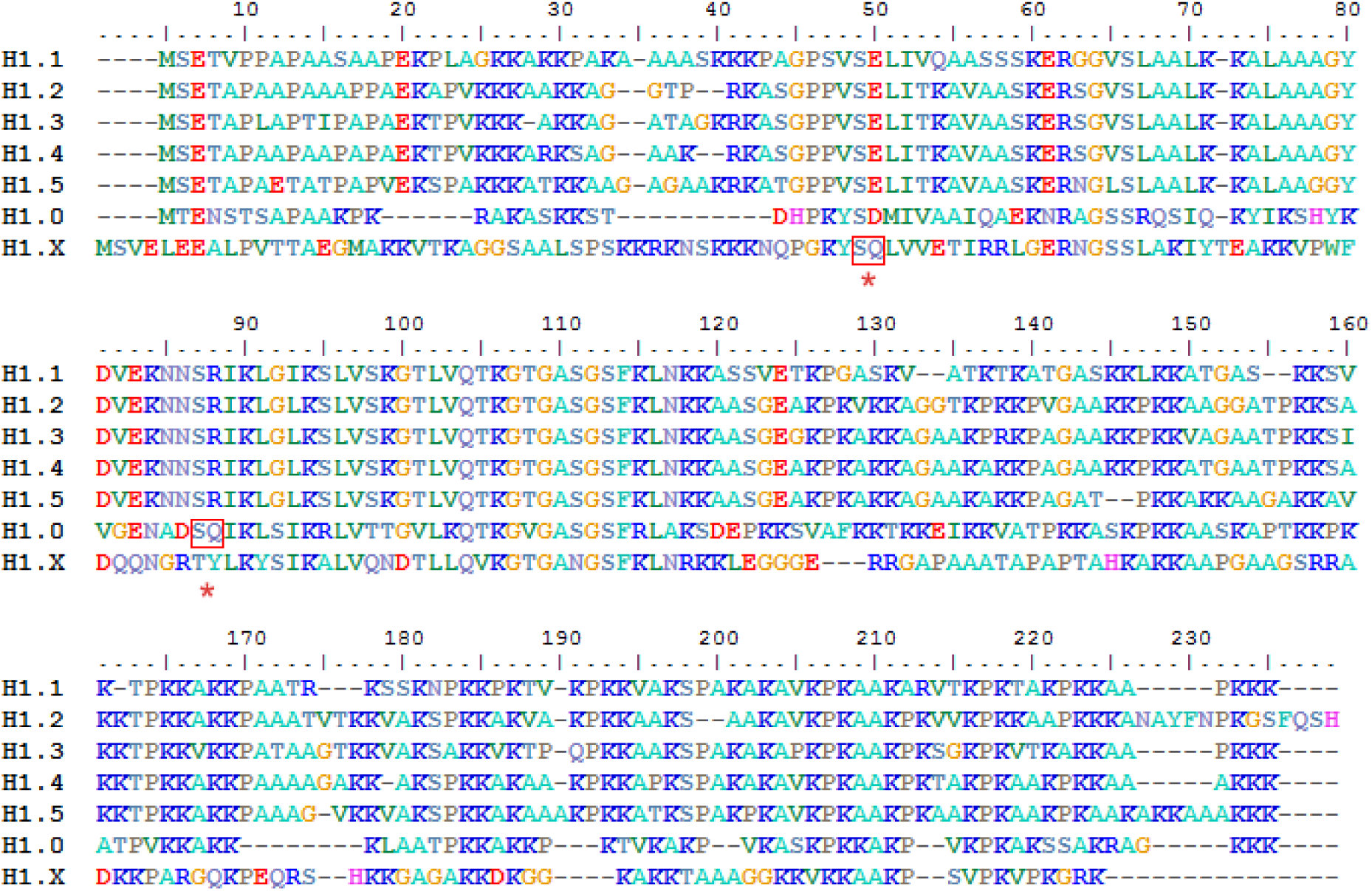
Amino acid sequence alignment of human linker histones. Linker histones were analysed to see if they contained putative ATM/DNA-PK phosphorylation sites. Two possible sites were found, one in H1.0 and the other in H1.X (boxed in red and highlighted by an asterix). Alignment of the linker histones illustrates the conservation of these sites amongst the somatic linker histones. Sequences were aligned using ClustalW program (www.ebi.ac.uk). Key - Alanine, Tyrosine and Phenylalanine, Glycine, Proline, Serine and Threonine, Aspartic acid and Glutamine acid, Tryptophan, Histidine, Lysine and Arginine, Isoleucine, Leucine, Methionine and Valine, Asparagine and Glutamine and Cysteine.

**Figure S2.**
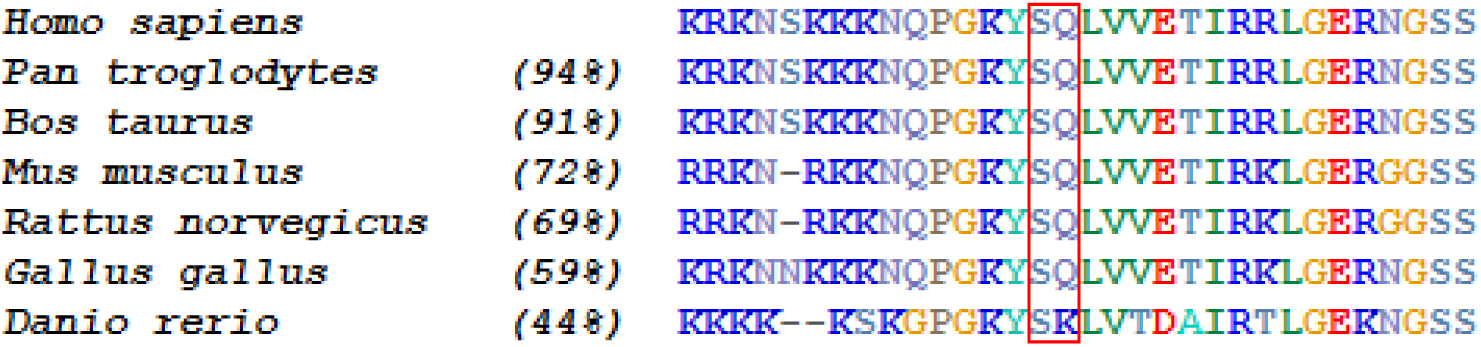
Amino acid sequence alignment of H1.X putative SQ site in humans and the orthologues in different species. Amino acid sequences of H1.X, or similar to H1.X (*P. troglodytes and B. taurus*), aligned to show conservation of the putative SQ phosphorylation site. The SQ site is highlighted with a red box showing conservation in all species excluding *D. rerio*. Percentages shown in brackets represent the % identity to *H. sapiens* full length protein. Sequences were aligned using ClustalW program (www.ebi.ac.uk). Genbank accession numbers for protein sequences used are given in **Error! Reference source not found.**. Key - Alanine, Tyrosine and Phenylalanine, Glycine, Proline, Serine and Threonine, Aspartic acid and Glutamine acid, Tryptophan, Histidine, Lysine and Arginine, Isoleucine, Leucine, Methionine and Valine, Asparagine and Glutamine and Cysteine.

**Figure S3.**
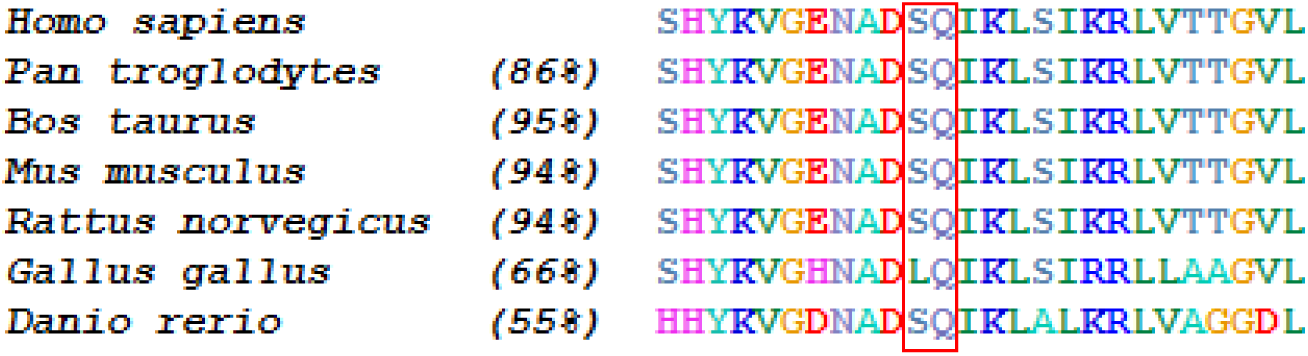
Amino acid sequence alignment of H1.0 putative SQ site in humans and the orthologues in different species. Amino acid sequences of H1.0, or hypothetical sequence (*P. troglodytes*), aligned to show conservation of the putative SQ phosphorylation site. The SQ site is highlighted with a red box showing conservation in all species excluding *G. gallus*. Percentages shown in brackets represent the % identity to *H. sapiens* full length protein. Sequences were aligned using ClustalW program (www.ebi.ac.uk). Genbank accession numbers for protein sequences used are given in **Error! Reference source not found.**. Key - Alanine, Tyrosine and Phenylalanine, Glycine, Proline, Serine and Threonine, Aspartic acid and Glutamine acid, Tryptophan, Histidine, Lysine and Arginine, Isoleucine, Leucine, Methionine and Valine, Asparagine and Glutamine and Cysteine.

**Figure S4.**
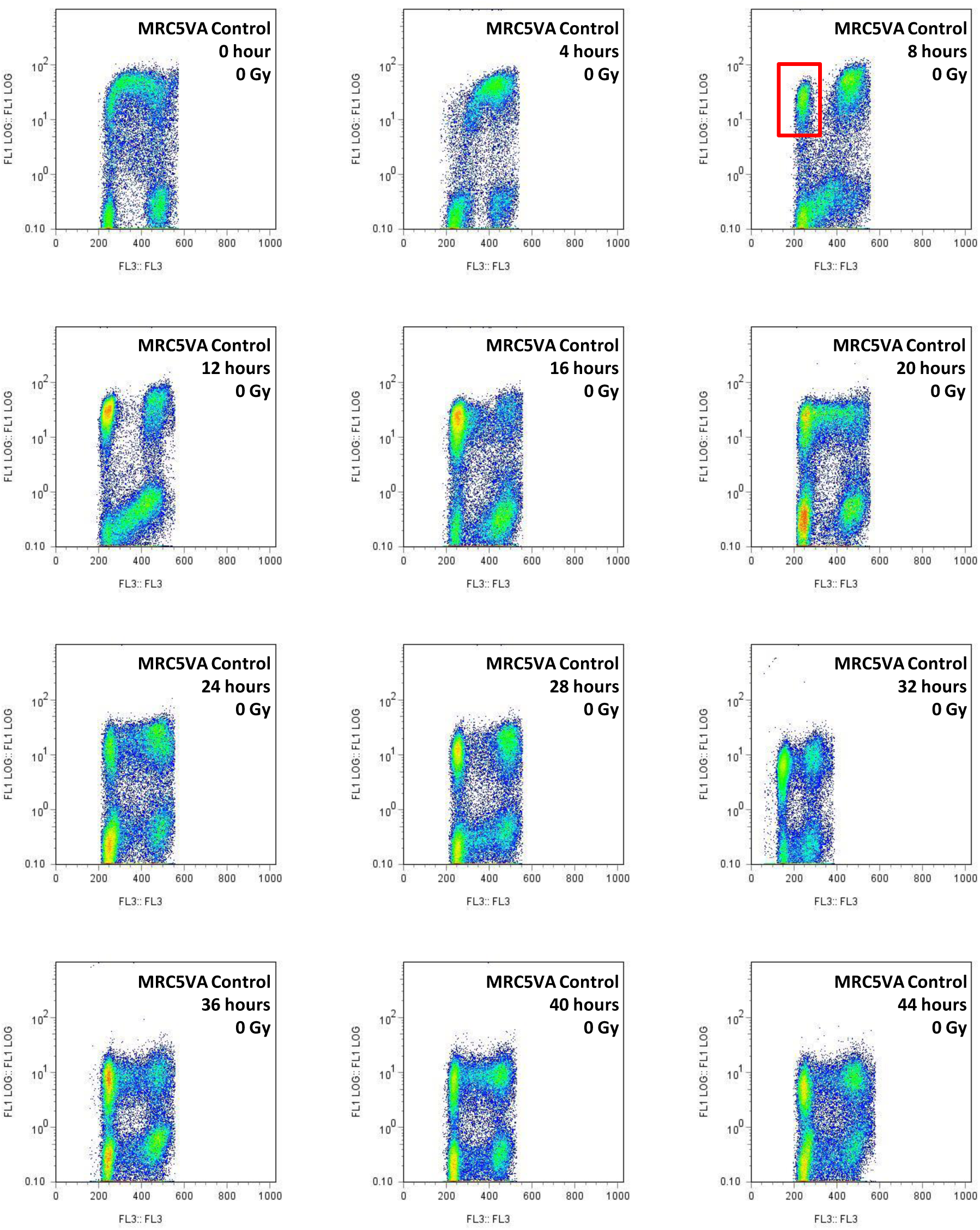
Bivarate cell cycle analysis of unirradiated MRC5VA control cells. MRC5VA cells were incubated in the presence of BrdU for 20 mins. Samples were harvested every 4 hours, labelled with fluorescent anti-BrdU antibody and Propidium Iodide and analysed using FlowJo Flow Cytometry Analysis Software (Tree Star, Inc). The red box (8 hours) shows the re-emergence of the G1 population following mitosis.

**Figure S5.**
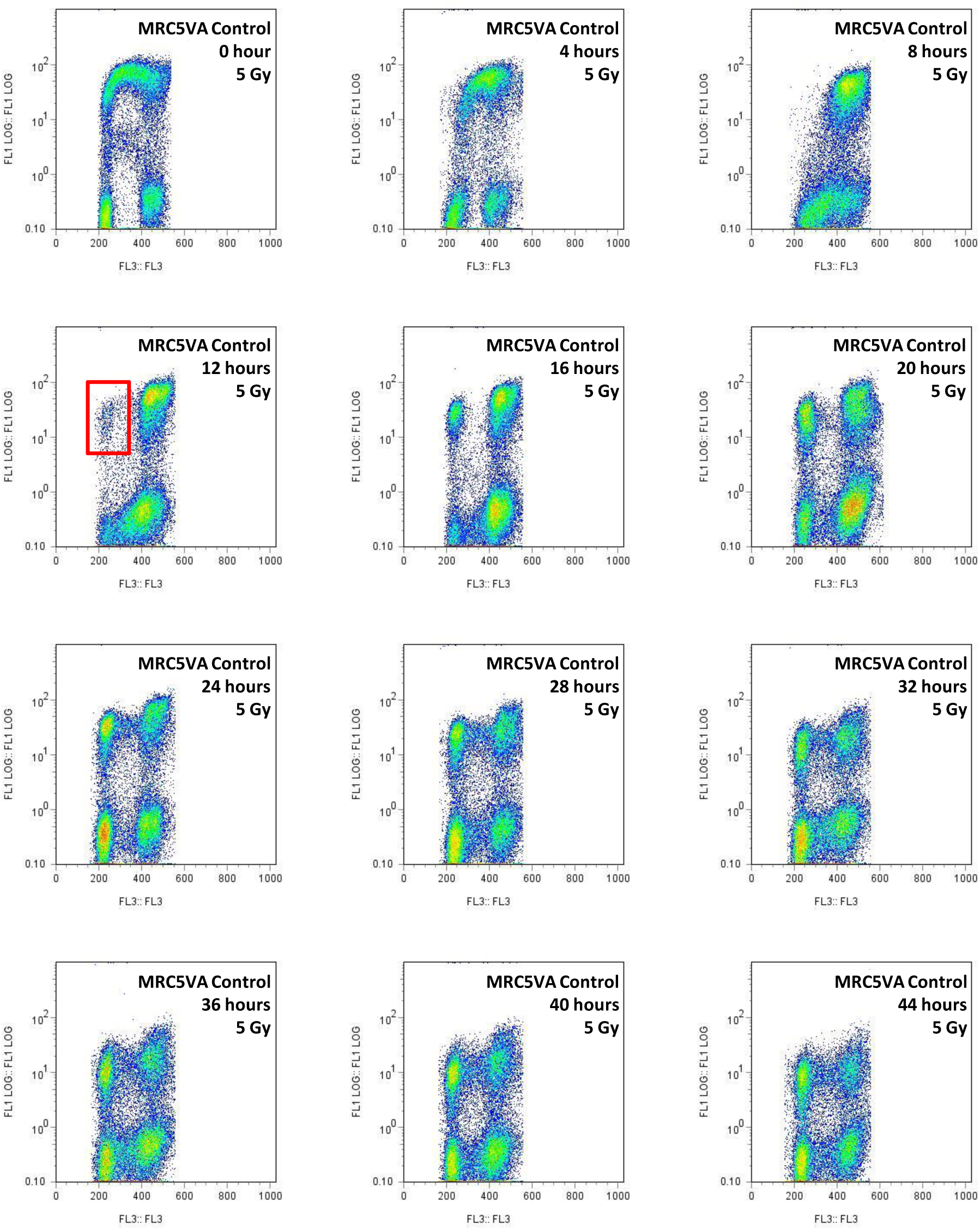
Bivarate cell cycle analysis of irradiated MRC5VA control cells. Irradiated MRC5VA cells were incubated in the presence of BrdU for 20 mins. Samples were harvested every 4 hours, labelled with fluorescent anti-BrdU antibody and Propidium Iodide and analysed using FlowJo Flow Cytometry Analysis Software (Tree Star, Inc). The red box (12 hours) shows the re-emergence of the G1 population following mitosis which is delayed by 4 hours compared to the un-irradiated sample (S1).

**Figure S6.**
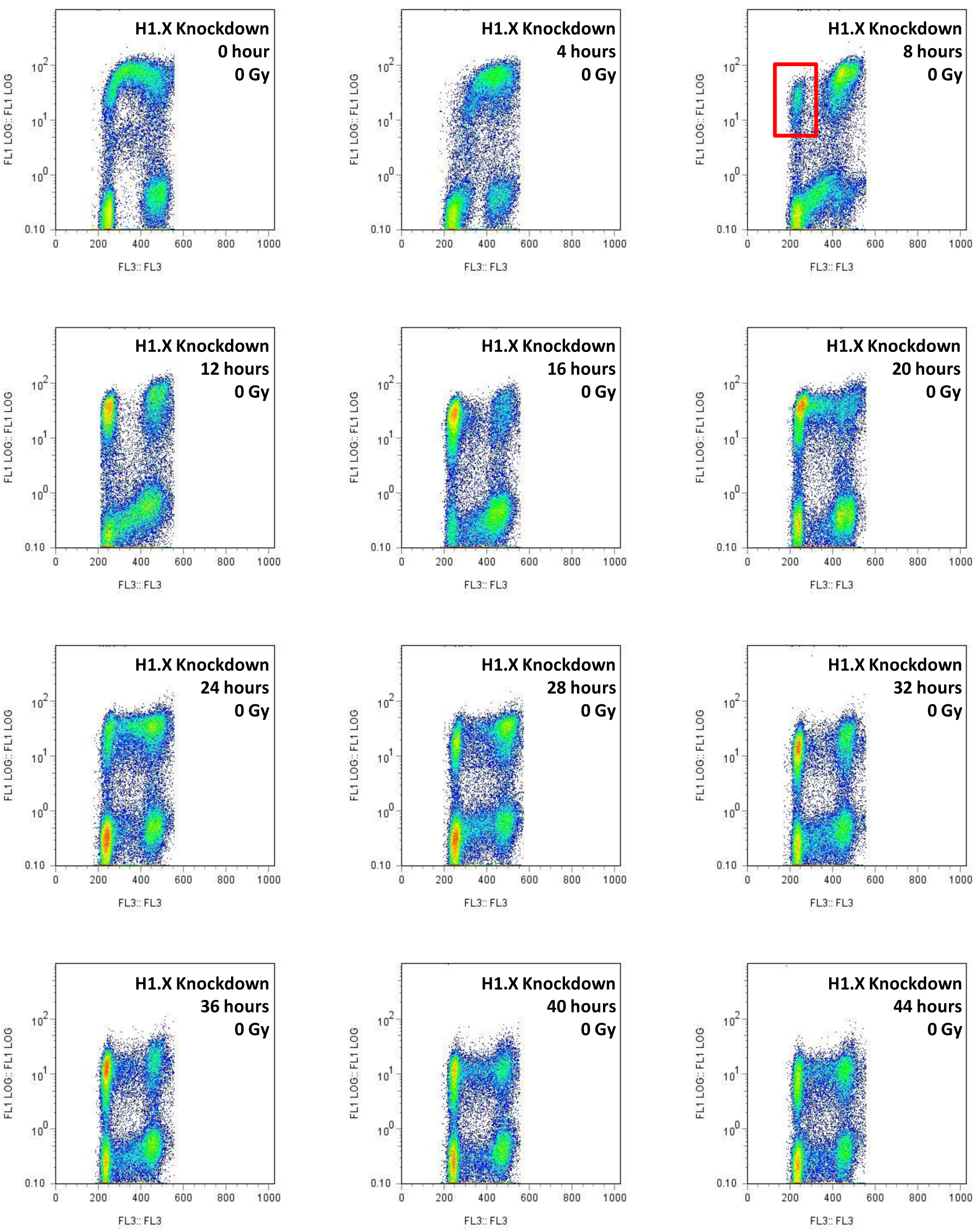
Bivarate cell cycle analysis of unirradiated MRC5VA cells depleted of H1.X. MRC5VA cells depleted of H1x were incubated in the presence of BrdU for 20 mins. Samples were harvested every 4 hours, labelled with fluorescent anti-BrdU antibody and Propidium Iodide and analysed using FlowJo Flow Cytometry Analysis Software (Tree Star, Inc). The red box (8 hours) shows the re-emergence of the G1 population following mitosis which is consistent with that seen in the controls (S1, S5).

**Figure S7.**
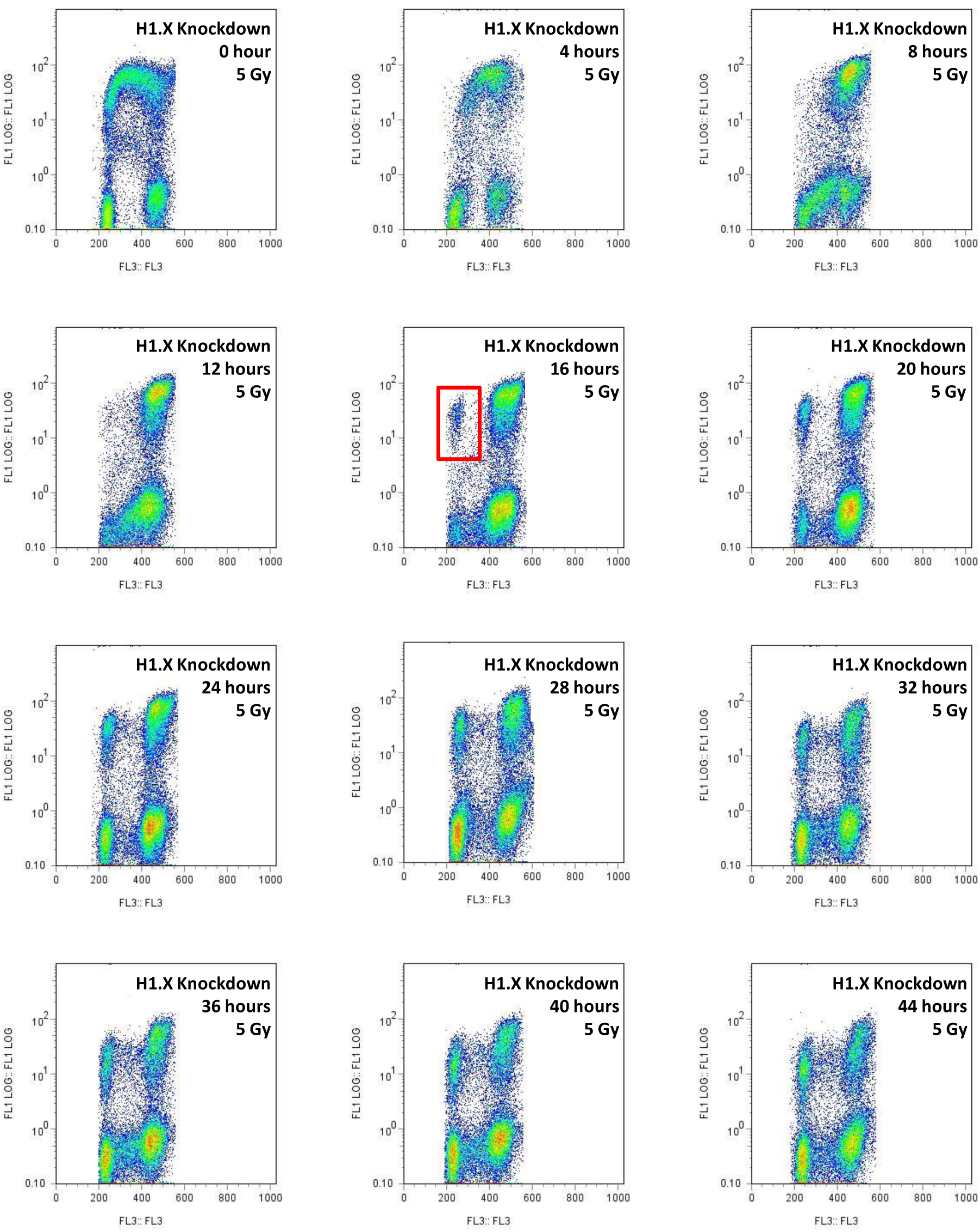
Bivarate cell cycle analysis of unirradiated MRC5VA cells depleted of H1.X. Irradiated MRC5VA cells depleted of H1x were incubated in the presence of BrdU for 20 mins. Samples were harvested every 4 hours, labelled with fluorescent anti-BrdU antibody and Propidium Iodide and analysed using FlowJo Flow Cytometry Analysis Software (Tree Star, Inc). The red box (16 hours) shows the re-emergence of the G1 population following mitosis which is delayed compared to the controls (Figures S2 and S6).

**Figure S8.**
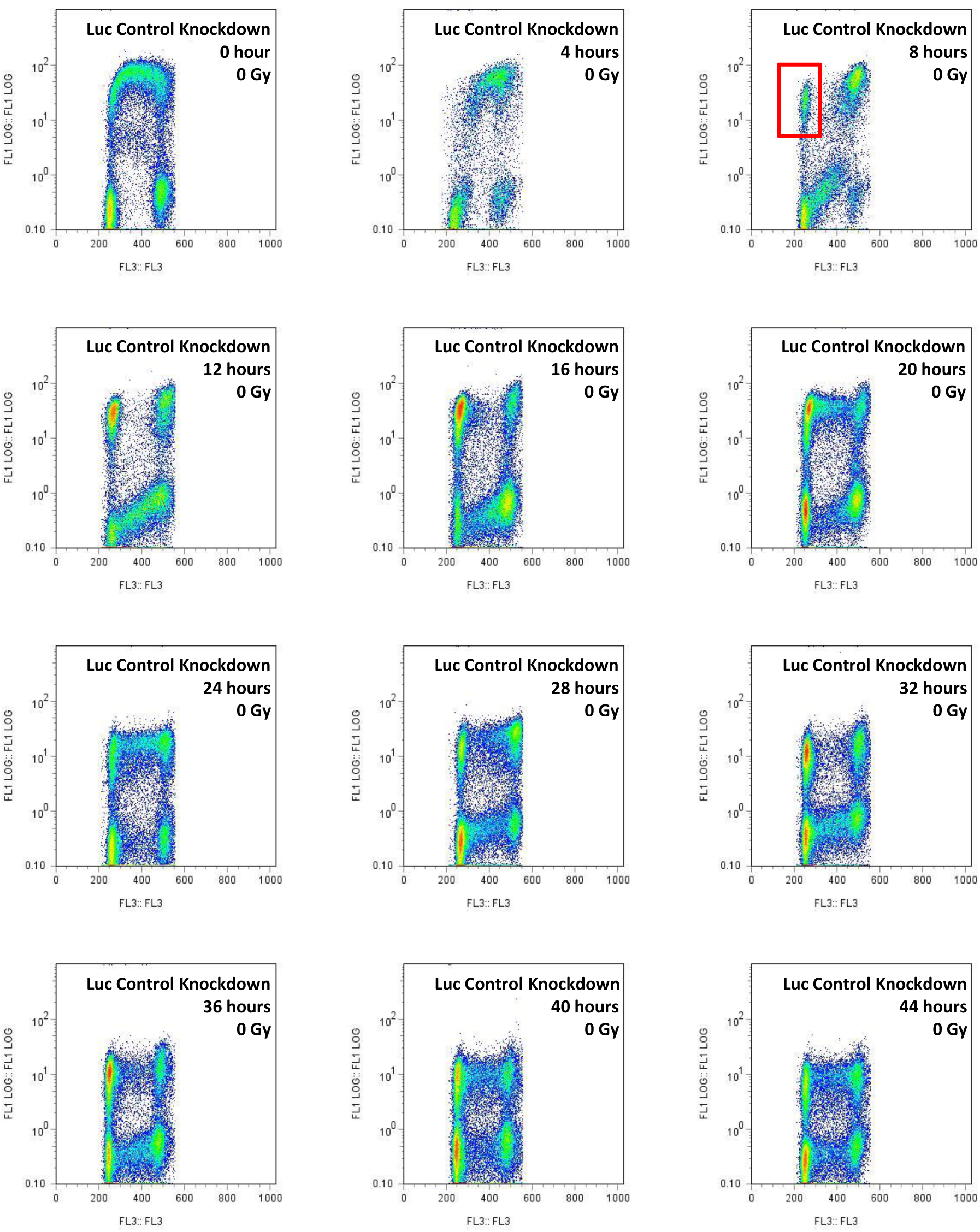
Bivarate cell cycle analysis of unirradiated MRC5VA cells treated with luciferase control siRNA. MRC5VA cells depleted with control Luc siRNA were incubated in the presence of BrdU for 20 mins. Samples were harvested every 4 hours, labelled with fluorescent anti-BrdU antibody and Propidium Iodide and analysed using FlowJo Flow Cytometry Analysis Software (Tree Star, Inc). The red box (8 hours) shows the re-emergence of the G1 population following mitosis.

**Figure S9.**
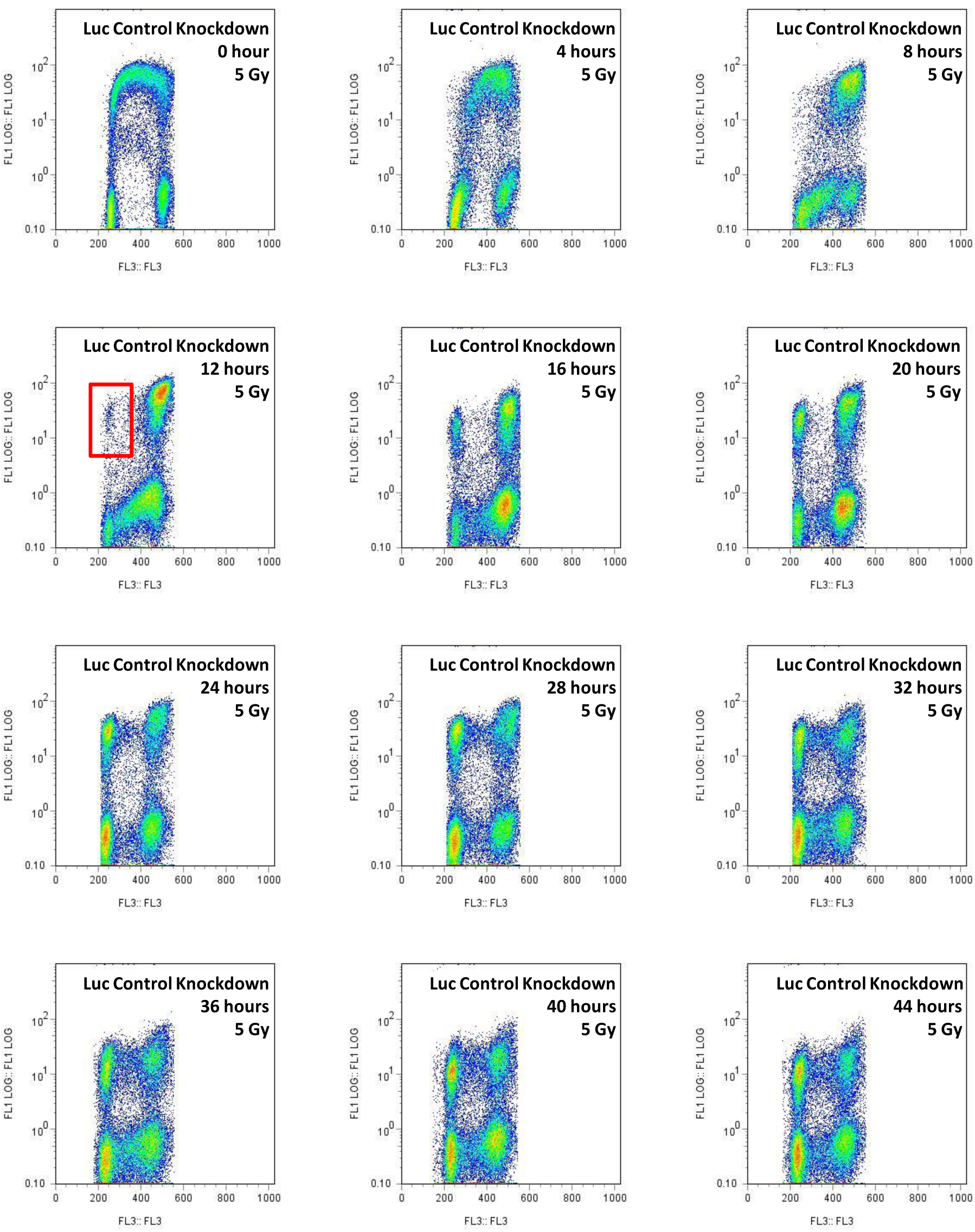
Bivarate cell cycle analysis of irradiated MRC5VA cells treated with luciferase control siRNA. Irradiated MRC5VA cells depleted with control Luc siRNA were incubated in the presence of BrdU for 20 mins. Samples were harvested every 4 hours, labelled with fluorescent anti-BrdU antibody and Propidium Iodide and analysed using FlowJo Flow Cytometry Analysis Software (Tree Star, Inc). The red box (12 hours) shows the re-emergence of the G1 population following mitosis.

**Figure S10.**
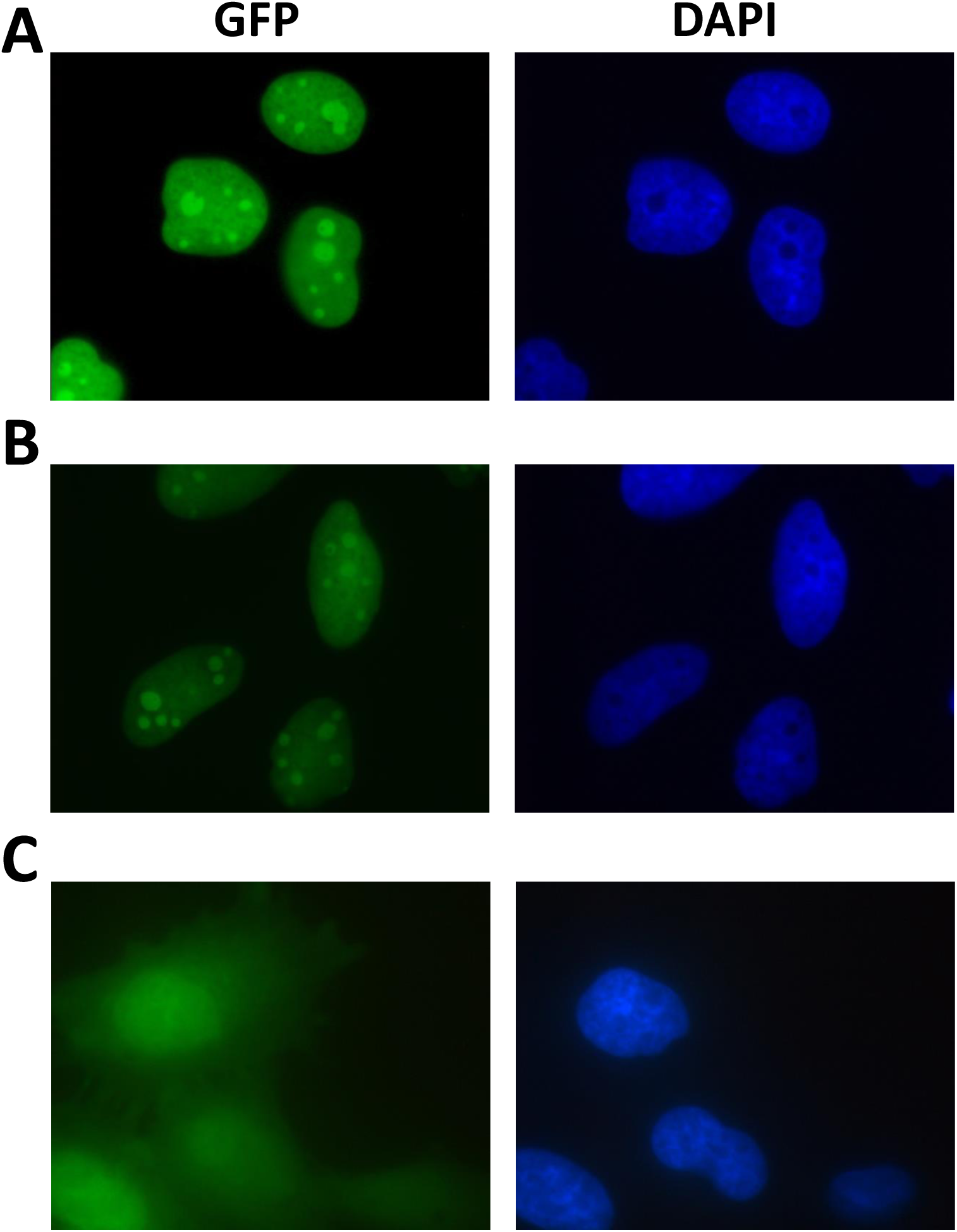
Generation of stable overexpressing eGFP-H1.X MRC5VA clones. Human H1x was cloned into the eGFP expression vector and stably transfected into MRC5VA cells. Stable clones were analysed by fluorescent microscopy and two clones were selected for further studies, labelled HD4 (Panel A) and HD11 (Panel B). Empty eGFP vector was also transfected into MRC5VA cells as a control (Panel C). GFP-tagged overexpressed H1x protein shows the same characteristic nuclear distribution profile with increased nucleolar staining as the wild type protein .

**Figure S11.**
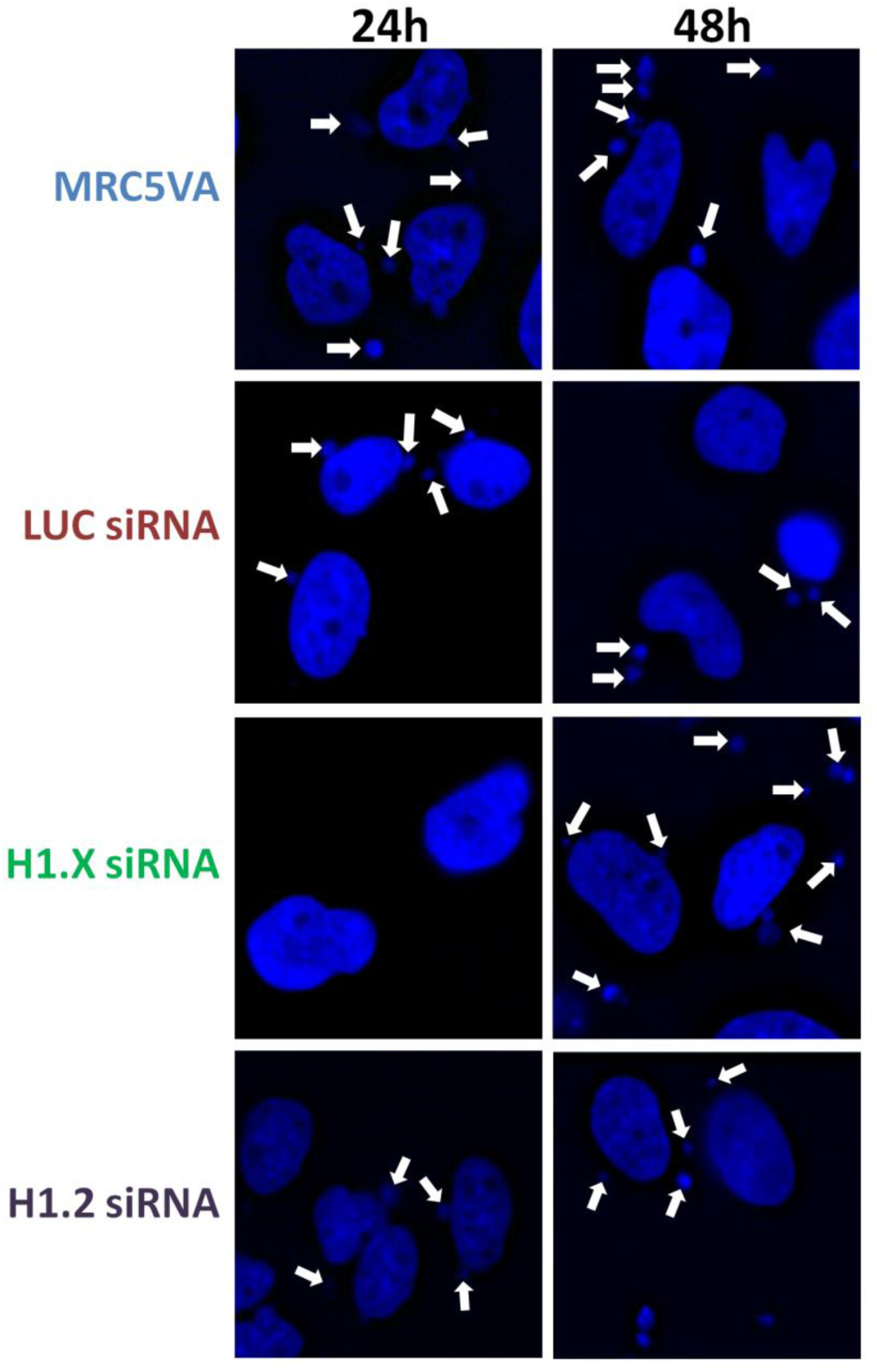
Micronuclei analysis at 24 and 48 hour post-irradiation. Micronuclei (labelled with white arrows) are highlighted in all samples at 24 and 48 hours post-irradiation. In the MRC5VA, LUC siRNA and H1.2 siRNA control cells there are micronuclei observed 24 hours post-irradiation. Cells depleted of H1.X show an absence of micronuclei 24 hours post-irradiation (majority of cells still held in G2M block), with significantly increased numbers appearing 48 hours post-irradiation.

**Figure S12.**
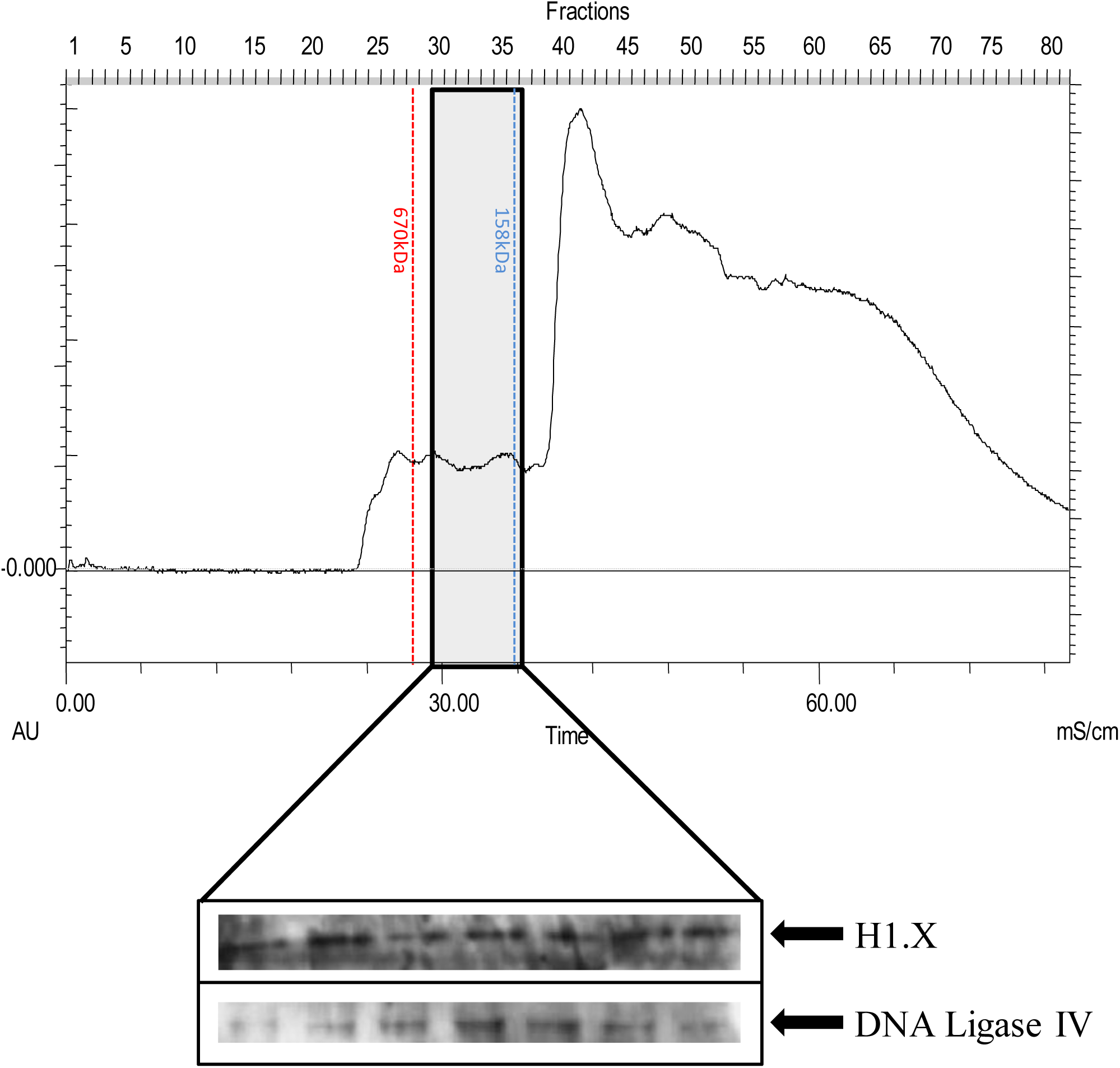
Gel Filtration analysis of H1.X in MRC5 whole cell extract. The whole cell extract had been prepared under low-ionic strength conditions (120mM KCl) and analyzed on Superose 200 gel filtration column. The bulk of H1.X protein co-eluted with DNA Ligase IV in the high-molecular weight region as delinated by the elution positions of thyroglobulin (670kDa) and ɣ-globulin (158kDa)

**Figure S13.**
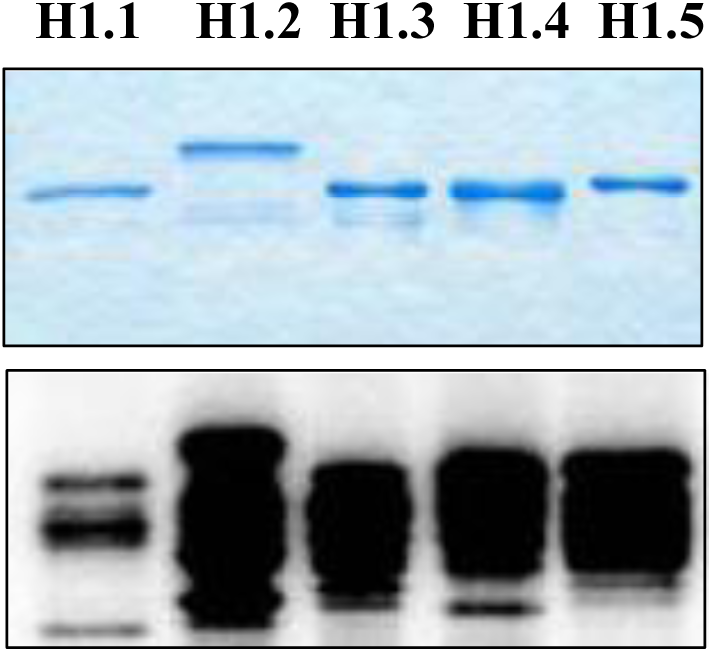
DNA-PK mediated phosphorylation of main linker histone variants *in vitro*. Individual purified linker histone variants are significantly phosphorylated *in vitro* by DNA-PK in the absence of consensus phosphorylation sequence. Non-canonical T146 phosphorylation of H1.2 had been recently shown to regulate its functional interaction with p53 (*15*).

## Methods

### Cell Culture

MRC5VA normal human epithelial lung fibroblasts were maintained in Dulbecco’s modified Eagle’s medium (DMEM) supplemented with 10% foetal calf serum (FCS), 3.0 mM L-glutamine, non-essential amino acids and 1% sodium pyruvate without antibiotics.

### RNAi

MRC5VA cells were seeded at a density of 1.5×10^4^ (6 well dish) or 1×10^6^ (T75) and transfected with 10nM siRNA duplex to H1x: (5’-CCAAGAAGGUUCCGUGGUUTT-3’), H1.2: 5’-AAGAGCGUAGCGGAGUUUCUCTT-3’, or a control siRNA duplex (CGUACGCGGAAUACUUCGA) using Interferin (AutogenBioclear). Cells were incubated for 48 h before further experiments were undertaken.

### Clonogenic Survival Assay

Clonogenic survival assays were performed as follows: MRC5VA cells were treated with siRNA constructs as described before being trypsinised and irradiated using a ^137^Cs source at a dose rate of 2.5Gy min^-1^. Following irradiation 50-500,000 cells were seeded into six well plates and incubated at 37°C in a humidified 5% CO^2^ atmosphere for 14 days. Colonies were stained with 0.25% crystal violet in 50% methanol. Colonies of ≥50 cells were counted.

### Bivariate Cell Cycle Analysis

MRC5VA cells were treated with siRNA constructs as described above before they were incubated with 20µM bromodeoxyuridine (BrdU) for 20mins. Cells were trypsinised, counted and divided into two aliquots, one of which was irradiated with 5Gy of ^137^Cs ɣ-radiation, the other was left unirradiated and used as a control. Aliquots of 3×10^5^ cells were seeded to allow a time point to be collected every 2 hours over a 24-hour period or every 4 hours over a 48-hour period time course. Cells were incubated for the indicated period before being trypsinized, washed and fixed with ice cold 70% ethanol.

Following fixation, cell suspensions were washed in PBS and treated with 2M HCl containing 0.1% pepsin for 20 mins at room temperature. Cells were washed and incubated with 1:50 dilution of anti-BrdU antibody (DAKO) in PNT buffer (PBS, 0.5% normal goat serum, 0.5% Tween-20) for 60mins. After this time, cells were washed before being incubated with 1:50 dilution of Alexa-Fluor 488 conjugated secondary antibody (Invitrogen) in PNT for 60mins. Cells were washed before being treated with 20µg/ml propidium iodide and analysed by FACS (Beckman Coulter Epics XL).

### Immunoblot analysis

Cells were sonicated in UTB buffer (8M urea, 150mM β-mercaptoethanol, 50mM Tris/HCl pH 7.5) or lysed in RIPA buffer (50mM Tris-HCl pH 8.0, 1% NP40, 0.5% deoxycholic acid, 0.1% SDS, 150mM NaCl and complete protease inhibitor mix (ROCHE)) and cellular debris removed by centrifugation.

Protein concentration was determined by using the BioRad Bradford Protein determination reagent. Proteins were fractionated by SDS-Page. Proteins were transferred to nitrocellulose and immunoblots were performed using the appropriate antibodies. The antibodies were used according to manufacturer’s instructions: anti-phospho-H2AX, phospho-ATM and H2A antibodies (Upstate Biotechnology), anti-Chk1 antibody (Santa Cruz), DNA-PK_CS_, and BRCA1 antibodies (Merck), anti-phospho-53BP1 and phospho-Chk1 antibodies (Cell Signaling), anti-53BP1 and Nbs1 antibodies (Novus), anti-phospho-SMC1 and phospho-DNA-PK_CS_ antibodies (Bethyl), anti-phospho-Nbs1 and phospho-Chk2 (R&D Biosystems), H1x antibody and H1.2 antibody (Abcam) and α-tubulin antibody (SIGMA). Antibodies to Chk2 were a gift from Dr. Stephen Elledge.

### H2AX Foci Formation and DNA Repair Protein Foci Formation

MRC5VA cells were grown on coverslips under standard growing conditions and treated with siRNA constructs and irradiated as described above. Following irradiation, the cells were allowed to recover for the indicated period of time (see results section) before being permeabilised with 10mM PIPES buffer, pH 6.8, (300mM Sucrose, 20mM NaCl, 3mM MgCl2, 0.5% Triton X-100). Next, cells were fixed in 4% paraformaldehyde before being blocked with 10% Foetal Calf Serum in Phosphate Buffered Saline (PBS). Cells were incubated with mouse monoclonal anti-γ-H2AX antibody, (Millipore Corporation, Billerica, MA), MDC1 antibody (made in house), 53BP1 antibody (Novus), BRCA1 antibody (Santa Cruz), or Rad51 antibody (Abcam) for 60mins at room temperature according to the manufacturer’s instructions. Cells were washed in PBS before being incubated with 1:500 dilution of Alexa Fluor 488-conjugated secondary antibody (Invitrogen) for 60mins at room temperature. Cells were washed before being mounted in Vectashield (VectorLabs, UK) containing 4′,6-diamidino-2-phenylindole (DAPI). Images were captured using a Zeiss Axioplan 1 microscope with a 100x objective. A minimum of 75 nuclei per experimental group were scored in multiple (at least three) independent experiments.

### Co-Immunoprecipitation

MRC5VA cells stably expressing pEGFP-H1x were grown to confluency and lysed (50mM Tris-HCl pH7.5, 1mM EGTA, 1mM EDTA, 50mM sodium fluoride, 5mM sodium pyrophosphate, 1mM sodium orthovanadate, 0.27M sucrose, 1% Triton X-100, 0.1% β-mercaptoethanol, and complete protease inhibitor cocktail (Roche)). One milligram of total protein was pre-cleared with protein G beads before the protein lysate was incubated with 4µg of primary antibody overnight at 4°C. The antibodies were used according to the manufacturer’s instructions: GFP and H1x antibodies (ABCAM), Ligase IV antibody (Santa Cruz) and in-house made rabbit polyclonal XRCC4 antibody. Complexes were isolated by incubating with protein G-beads for 4 hours at 4°C before proteins were eluted in 1x SDS buffer without reducing agents at 40° C for 20mins.

### Purification of Recombinant H1x and all other linker histone variant proteins

Amino-terminal histidine-tagged recombinant human H1 variants were expressed from pET28b expression vector (Invitrogen) in BL21 (DE3) E. coli cells and purified by affinity chromatography and dialysis (see Supplementary Information for more details). Purified human proteins were quantified using a BCA protein assay (Pierce).

### In Vitro Ligation Assay

The ligation reactions were performed using established procedure as follows: the indicated amounts of proteins were incubated for 10 minutes at 37^0^C in 30 µl reaction mixture (66 mM Tris-HCl, 5 mM MgCl_2,_ 1 mM DTT, 1mM ATP, 0.5mg/ml BSA, pH 7.5) with 70fmol of the *AflIII-PstI* fragment of Bluescript plasmid as a substrate (ɣ-^32^P-ATP labeled on the 5’-end). Reactions with linker histones were pre-incubated for 10 minutes on ice with indicated amounts of protein, and ligation was started by adding the LX complex or T4 DNA ligase and transfer to 37^0^C. After incubation, the reactions were deproteinized in 0.6% SDS and 0.6 mg/ml proteinase K (SIGMA) for 10 minutes at 37^0^C, phenol/chloroform extracted and precipitated with Pellet-Paint co-precipitant (Novagen). Aliquots of the reactions were run on 0.8% agarose gels. Dried gels were analyzed and quantified using a STORM Phosphorimager (Molecular Dynamics).

### Electrophoresis Mobility Shift Assays

Indicated amounts of proteins were incubated with 70fmol of the *AflIII-PstI* fragment of BLUESCRIPT plasmid as a substrate (ɣ-^32^P-ATP labeled on the 5’-end) in the reaction buffer identical to the ligation buffer without magnesium ions for 10 minutes on ice. The DNA protein complexes were resolved on 0.8% agarose gels. Dried gels were visualized and analyzed using STORM Phosphorimager (Molecular Dynamics).

### Pulse-field gel electrophoresis

After 48-50 h incubation with ^14^C-thymidine, cells in stationary phase were released for a 2h chase period and mixed gently with an equal volume of a 1% solution of low melting point agarose (BRL) in PBS at a final density of 2.5-3.0 ×10^6^ cells/ml to form agarose plugs. After solidification, plugs were irradiated in air on ice with 240 kVp X-rays at a dose rate of 2.9 Gy/min. Immediately after irradiation, the cells were lysed on ice with 3 volumes of lysis solution (0.5 M EDTA, 1% N-lauroylsarcosine, 1mg/ml proteinase K) and incubating at 50° for 40h. To investigate DNA DSB repair, the irradiated inserts (together with unirradiated controls) were placed into 7 ml of pre-warmed complete MEM in culture dishes, incubated under normal growth conditions for various time intervals and then lysed as described above. After lysis, DNA samples in agarose inserts were extensively washed 5 times against 100 volumes of TE buffer to avoid any remaining proteinase K and detergent contamination.

Agarose gels (0.8%, BRL ultraPURE) were cast in 0.5x TBE buffer (1x TBE: 90 mM Tris base, 90 mM boric acid and 2.5 mM EDTA). Electrophoresis conditions used were: initial switching time - 30min, final switching time – 30min, running time - 48 hours, voltage - 1.5V/cm, angle - 120°, temperature - 14°C, using a CHEF-DR III apparatus (BIORAD). Gels were analysed using STORM Phosphorimager.

### Structural H1x/DNA modelling

The H1x solution structure (2LSO conformer 1) was used for modeling purposes. Electrostatics was generated for the non-phosphorylated and phosphorylated forms using a CHARMM forcefield in PDB2PQR according to the Dolinsky method and visualised using Pymol. Structural alignment of H1x with CtsR in complex with a 26bp DNA duplex (3H0D) was performed in Pymol. The DNA of the template was replaced with an 11bp canonical B-DNA helix and then the H1x DNA complex was energy minimised using CNS 1.2.

